# Protist parasite infection alters phytoplankton-derived metabolites and restructures coastal bacterial communities

**DOI:** 10.64898/2026.12.01.770195

**Authors:** Sean R. Anderson, Philip F. Place, Natalie R. Cohen, Kelsey L. Poulson-Ellestad, Elizabeth L. Harvey

**Affiliations:** Skidaway Institute of Oceanography, University of Georgia, Savannah, GA, USA; University Instrumentation Center, University of New Hampshire, Durham, NH, USA; College of Science, Health and Pharmacy, Roosevelt University, Chicago, IL, USA; Department of Biological Sciences, University of New Hampshire, Durham, NH, USA

**Keywords:** *Amoebophrya*, Syndiniales, parasitism, metabolomics, metabarcoding, metatranscriptomics, bacteria, infection, carbon cycling, dissolved organic matter

## Abstract

Labile dissolved organic matter (DOM) released through phytoplankton mortality influences microbial production and biogeochemical cycling. Widespread protist parasites are likely to contribute to the turnover of this material through infection and lysis, yet their effects on DOM composition and subsequent microbial processing remain poorly understood. We applied a multi-omics approach to characterize host-parasite dynamics and exometabolites over a 4-d infection cycle in the parasite *Amoebophrya* sp. and the dinoflagellate host *Scrippsiella acuminata*. Field incubations then tested the impact of infection-derived filtrate on coastal bacterial communities using time-resolved DNA metabarcoding and RNA sequencing at the experimental endpoint (48 h). Infection significantly influenced exometabolite composition, which included 185 features enriched relative to host- and spore-only controls and was represented by compounds like benzoic acids, amino acids, and dicarboxylic acids. Exposure to host- and infection-derived filtrates increased heterotrophic bacterial abundance ∼2.5-fold compared to the media control. Infection-derived filtrate led to greater restructuring of the bacterial community over time, marked by decreased diversity, a shift toward Rhodobacterales and Cytophagales, and a disproportionate contribution of Leptospirales to differential transcript abundance relative to their overall presence in the dataset (<1% of transcripts). Functional profiles were similar between host- and infection-derived DOM, although the latter elicited greater representation of differentially expressed genes associated with energy metabolism, signal transduction, cell wall/membrane biogenesis, lipid transport, and cell motility. These findings provide an experimental link between intracellular protist parasitism, labile DOM, and bacterial activity, supporting a pathway through which widespread protist parasites can influence carbon cycling within microbial food webs.

## Introduction

Around half of primary production (∼20 Pg C yr^-1^) is released by phytoplankton as metabolites, a complex suite of low-molecular-weight compounds that contribute greatly to the labile pool of dissolved organic matter (DOM) in the oceans [1]. Most labile DOM is produced by phytoplankton as they grow, die, or are consumed by zooplankton [2]. This material fuels bacterial production [3], while individual metabolites can shape microbial cell signaling and species interactions [4]. In addition, these compounds are chemically diverse, often present in pico- to nanomolar concentrations, and can be consumed within hours, making their composition and ecological effects difficult to resolve [1, 5]. This is true of compounds released via parasite lysis, which has been proposed as an important source of DOM in aquatic food webs [6]. Yet, the chemical composition of metabolites generated during parasite infection and their subsequent impact on microbial communities remain largely unknown.

Syndiniales (marine alveolates or MALV) are consistently among the most abundant and diverse parasitic protists in marine 18S rRNA surveys [7–9] and infect a broad range of plankton hosts, including bloom-forming dinoflagellates, ciliates, and metazoans [10–12]. Members of the genus *Amoebophrya* (MALV-II) are among the few protist parasites in culture, allowing for closer examination into host-parasite interactions [13, 14]. Infection begins when free-living dinospores enter a host and develop intracellularly in the nucleus, ultimately lysing the cell and producing hundreds of new dinospores within several days [15–17]. Infected dinoflagellates can remain photosynthetically and metabolically active through much of this process, even as the parasite grows and redirects host resources to support increased spore biomass [18–20]. Physiological host remodeling is well recognized in viral lytic infection [21] and may likewise alter the composition of host-derived DOM through intracellular protist parasitism.

DOM composition is known to influence bacterial communities and their metabolic responses [22], ultimately affecting secondary production and the movement of carbon and nutrients through microbial food webs. Changes in bacterial production, community composition, and/or gene expression have been observed following the input of DOM from viral lysis [23], zooplankton excretion [24], and actively growing phytoplankton [25, 26]. In the case of Syndiniales, previous estimates suggest that ∼31-48% of host biomass can be converted into parasite dinospores during infection [27, 28], leaving a substantial fraction potentially available for remineralization or other particulate and dissolved pathways. However, this process has not been directly explored, and it remains unclear how natural bacterial communities respond to DOM generated through protist infection. Given the global presence of Syndiniales, resolving how infection alters phytoplankton-derived DOM and how bacteria process this material is important to understand the fate of parasite-mediated carbon.

We used a multi-omics approach to investigate how infection by the marine protist parasite *Amoebophrya* sp. alters extracellular metabolite composition and how infected metabolites may influence coastal bacteria. We first characterized temporal changes in the extracellular metabolome over a 4-d infection cycle of the dinoflagellate host *Scrippsiella acuminata* and identified broad metabolite classes that were enriched following parasite infection and lysis. We then performed bottle incubations that exposed coastal bacterial communities to DOM collected from infected and uninfected cultures. We tracked bacterial community succession at 6, 24, and 48 h using 16S rRNA amplicon sequencing, with metatranscriptomics applied at the experimental endpoint. Our study provides new insights into protist parasitism and its effects on the chemical composition and processing of phytoplankton-derived DOM.

## Materials and Methods

### Culture conditions and infection experiment

Phytoplankton cultures were obtained from the Roscoff Culture Collection [29]. Host cultures of *Scrippsiella acuminata* (RCC 1627) were maintained in 0.2 µm sterile-filtered autoclaved seawater enriched with f/2-silica [30]. Hosts were transferred into fresh media every 7-10 d to maintain exponential growth. *Amoebophrya* sp. spores (RCC 4401) were inoculated every 2-3 d with exponentially growing hosts at a ratio of 1:1 spore to host by volume to maintain infection. The strain of *Amoebophrya* sp. (A142) used in all experiments was originally isolated from the Rance Estuary in France (48.31° N, 1.58° W). It belongs to the MALV-II sub-clade 5 and is known to infect *S. acuminata* [14]. All cultures were kept at 18°C on a 12-h light-dark cycle at 80-100 µmol photon m^-2^ s^-1^. Host and spores were non-axenic but were cultured under sterile conditions [15].

To prepare for the infection experiment, fresh *Amoebophrya* sp. spores were filtered through 10 µm mesh to remove any remaining hosts [31]. Spores were added into healthy *S. acuminata* cultures in triplicate 1.2-l bottles at a ratio of 1:1 spore to host (∼10^3^ cells ml^-1^) by cell densities [15]. Control treatments, including spore-only, host-only, f/2 media, and Milli-Q water, were included in triplicate along with the infected treatment. Host and spore densities in the respective controls vs. infected bottles were similar at time zero. Bottles (15 total) were maintained at culture conditions and sub-sampled daily over a 4-d infection cycle for cell counts, bulk dissolved organic carbon concentration (see SI Material), and untargeted metabolomics. Two biological replicates per treatment were sampled on day 3.

Cell concentrations of hosts and spores in the infected and control bottles were enumerated daily from two separate flow cytometry runs (Fig. S1). For hosts, 200 µl aliquots were sampled from replicate bottles, added to a 96-well plate, and run live on a Guava easyCyte HT (Millipore) flow cytometer. Hosts were distinguished using predefined gates based on forward scatter and chlorophyll fluorescence (692 nm). For spores, 198 µl aliquots were added to a plate, stained with 100x SYBR Green (Thermo Fisher), and incubated in the dark at room temperature for 20-30 min [19]. Spore populations were detected by forward scatter and green fluorescence (512 nm) from SYBR-Green stained DNA [19]. Percent of hosts infected was conservatively estimated from fixed samples using parasite-associated green autofluorescence [15] to distinguish infected from uninfected hosts. See SI Material for more details.

### Untargeted metabolomics

Solid phase extraction (SPE) was performed as in [32, 33] to concentrate exometabolites collected over the infection cycle. Briefly, ∼250 ml per bottle was gently filtered through 0.2 µm-47 mm polycarbonate filters to remove biomass, acidified to pH 2-3, and passed through HyperSep C18 PPL cartridges (Thermo Scientific). Filtration volumes were recorded for normalization. Metabolites were eluted in HPLC-grade methanol, concentrated and nearly dried under vacuum filtration, and resuspended in 95:5 Milli-Q water:acetonitrile prior to LC-MS. Deuterated biotin (0.05 mg ml^-1^) was added as an internal standard, and a pooled quality-control sample was generated from aliquots of all extracts [32, 33]. Samples were analyzed at the UNH University Instrumentation Center on an ultra-high-performance liquid chromatography system (Vanquish Core) coupled with an Orbitrap Exploris 120 mass spectrometer (Thermo Scientific) in negative ion mode. Raw MS1 and MS2 data were converted to mzML using msConvert [34] and processed in MZmine v4.9.14 for peak detection and alignment [35]. Background and contaminant features identified from acetonitrile and mobile-phase controls were removed from the experimental feature list. MZmine yielded a table of MS1 features and intensities based on peak areas, with features defined as unique combinations of mass-to-charge ratios (*m/z*) and retention times (Table S1).

The feature table was imported into R (v4.4.2) for curation and downstream analyses. Average peak intensities of features in the f/2 media controls were subtracted from features in the corresponding experimental samples. Features were set to zero if they were not present in at least 2/3 (or 1/2) replicates for any given treatment and were removed if not present in any sample thereafter. Feature intensities were normalized to SPE filtration volume, log-transformed, and mean-centered and scaled prior to multivariate analysis. Exometabolite composition was visualized using principal coordinates analysis (PCoA) based on Euclidean distances. Differences in exometabolite composition were tested with permutational multivariate analysis of variance (PERMANOVA) in vegan with 9999 permutations [36]. Time and treatment x time were treated as predictor variables, with permutations restricted within replicate cultures. Differential abundance of metabolites was assessed using empirical-Bayes linear models in *limma* [37]. Feature intensities were log transformed, and analysis accounted for sampling time and repeated measurements from the same bottle.

Features with adjusted *P*-values < 0.05 (Benjamini-Hochberg or BH) were considered significant. Infection-associated features were identified by comparing infected cultures with host- and spore-only controls. Features were classified as infection-enriched (or depleted) only when significantly different from both controls in the same direction.

To obtain putative compound class annotations, MS/MS spectra were analyzed in SIRIUS (v6.3.7) using the CANOPUS workflow [38]. SIRIUS predicted molecular formulae from fragmentation spectra, while CANOPUS assigned compound classes according to the ClassyFire ontology. Compound assignments (subclass level) with posterior probabilities ≥0.5 were retained and merged with differential analysis results in R to characterize metabolite classes that were enriched or depleted during infection. Additional details on SPE preparation, LC-MS settings, quality control, and feature detection are in the SI Material.

### Bacterial-DOM incubations

We filtered 3-d infected *S. acuminata* host cultures, as well as host-only and f/2 media, through 0.2 µm filters to isolate different sources of DOM. Filtrates were stored at 4°C for <1 h before being combined with bacteria from natural seawater. Surface water (20 l) was collected via Niskin bottle off the UNH Coastal Marine Laboratory pier (Portsmouth Harbor, NH) at high tide. Seawater was brought back to the UNH lab within 1 h and passed through a 1.2 µm filter to isolate bacteria. Filtered seawater (500 ml) was combined with 1.5 l of filtrate into triplicate 2-l bottles. Nine bottles were left to incubate at ambient conditions for 48 h in a flow-through crab trap fixed to the pier. Bottles were sampled after 6, 24, and 48 h for DNA/RNA, where ∼500 ml per bottle was filtered through 0.2 µm-47 mm polycarbonate filters and stored at −80°C. An initial bacterial community (time zero) was also sampled in triplicate.

Total DNA and RNA was extracted from filters using the ZymoBIOMICS DNA/RNA Miniprep kit (Zymo; Cat # R2002). We followed manufacturer instructions, which included sequential steps for DNA and RNA extraction, the latter including on-column DNase I digestion. DNA/RNA concentrations were measured via Qubit HS kits (Thermo Scientific). RNA integrity was assessed using a Bioanalyzer 2100 (Agilent). DNA was submitted for all time points and bottles, whereas RNA was submitted for bottles at 48 h, due in part to often lower RNA concentrations in the host and f/2 media treatments at 6-24 h (Table S2). Only two replicates were included for f/2 media. A blank filter was extracted as a negative DNA control. Triplicate samples were also collected and run via flow cytometry to estimate bulk heterotrophic bacterial abundances (see SI Material).

### DNA metabarcoding

The V4-V5 region of the 16S rRNA gene was amplified using the universal 515F-Y/926R primer pair [39]. These primers target multi-domain biodiversity across prokaryotes, protists, and metazoa [40]; however, we focused on prokaryotes to explore the response of bacteria to labile DOM and because our approach filtered out most >1.2 µm organisms. PCR products were submitted to the Michigan State University (MSU) Genomics Core for secondary PCR and sequencing. A second PCR was performed at MSU using dual Illumina indices. Amplicon sequencing was run on an Illumina MiSeq (2 x 250 bp). See SI Material for details.

Primers were removed from reads with Cutadapt [41] and reads were processed in QIIME 2 [42] using paired-end DADA2 to infer amplicon sequence variants (ASVs; [43]). Taxonomy was assigned with a Naïve Bayes classifier trained against SILVA v144 [44] and trimmed to the primer region. Chloroplast, mitochondrial, and phylum-unassigned ASVs were removed (328 ASVs), along with singletons (287 ASVs). Resulting ASV count, taxonomy, and metadata files were imported into R. Samples were rarefied to the minimum read count (68553 reads), yielding 4334 ASVs across 30 samples.

Relative abundance was observed at the order level with stacked bar plots. Observed richness and Shannon diversity index were estimated in phyloseq [45]. Differences in alpha diversity were assessed using linear mixed-effects models with treatment, sampling time, and their interaction as fixed effects and replicate bottle as a random effect to account for repeated sampling. Pairwise comparisons were performed using estimated marginal means with Tukey adjustment. Community composition was visualized using PCoA with Bray-Curtis dissimilarities. Effects of time and treatment x time were tested using PERMANOVA with permutations restricted within replicate bottles [36]. The initial community was included as a reference but excluded from formal treatment analyses because it was only sampled at time zero.

### Metatranscriptomics

RNA libraries for eight samples (T48 host-only, infected, and media) were prepared at the MSU Genomics Core. Total RNA was rRNA depleted with Qiagen FastSelect rRNA depletion kits, followed by cDNA synthesis and library preparation with the KAPA HyperPrep Kit (Roche). Libraries were indexed, pooled, and quantified by Invitrogen Collibri Library Quantification qPCR assays. Paired-end sequencing (2 x 150 bp) was run on an AVITI platform (Element Biosciences), yielding an average of ∼57 million read pairs per sample (Table S3).

Reads were quality trimmed with Trimmomatic (v0.39; [46]), depleted of residual rRNA using RiboDetector (v0.3.1; [47]), and coassembled across samples with MEGAHIT (v1.2.9; [48]) to generate a shared reference metatranscriptome. Reads from each sample were mapped independently to the coassembly with Salmon (v1.10.3; [49]).

Raw counts were retained for differential expression analysis, whereas transcripts per million (TPM) were used for visualization of relative transcript abundance. Taxonomic assignments were generated for assembled contigs using Kaiju (v1.10.1; [50]) against the NCBI nr protein database. Open reading frames (ORFs) were predicted with Prodigal (v12.3; [51]) and proteins longer than 50 amino acids were clustered using MMseqs2 [52]. Functional annotations were assigned using eggNOG-mapper v5 [53]. For contigs with multiple ORFs, only the highest-scoring annotation was retained.

Taxonomic assignments, functional annotations, and transcript counts were merged in R using shared MEGAHIT contig identifiers. Relative transcriptional composition was visualized by principal component analysis (PCA) of variance-stabilized transcript counts. Relative transcript abundance was summarized at the order level using TPM-normalized counts and visualized as stacked bar plots. Contigs with <10 total reads across samples were excluded before differential expression analysis. Differential transcript abundance was assessed using DESeq2 [54] on raw counts across the complete bacterial metatranscriptome to compare host- and infection-derived DOM treatments. Shrinkage estimates of log2 fold change were applied, and contigs with BH-adjusted *P*-values < 0.001 were considered differentially expressed and were further examined.

Differentially expressed contigs were classified according to their Cluster of Orthologous Groups (COGs) generated by eggNOG-mapper. COG annotations classified genes into 25 functional categories that reflect information storage and processing, cellular processes and signaling, and metabolism. Poorly characterized categories (R, general function prediction only; and S, function unknown) were excluded from visualization.

Only contigs with a single COG assignment were retained for functional comparisons. The proportional contribution of each COG category was calculated separately for host- and infection-enriched contig sets. To visualize dominant transcriptional responses, differentially expressed contigs were summarized by taxonomy and functional annotation. For COG categories that were more strongly represented in infection-derived DOM, contigs with the largest absolute shrunken log2 fold changes were visualized. TPM values were log-transformed, standardized as Z-scores, and arranged as heatmaps using the pheatmap package in R [55].

## Results

### Host-parasite infection dynamics

Host and spore populations were monitored alongside exometabolites over a 4-d infection cycle that included host-only, spore-only, and infected (host + spores) treatments (Fig. 1A-B). Host concentrations in the infected bottles did not increase during the experiment, whereas host-only controls increased steadily over time and reached a maximum of 7246 ± 993 cells ml^-1^ (mean ± SD) after 4 d (Fig. 1A). Spore concentrations in the infected cultures declined to 133 ± 106 cells ml^-1^ during the first two days of the experiment, before increasing rapidly on days 3-4 and reaching a maximum of 24600 ± 2905 cells ml^-1^ on day 4 (Fig. 1B). In contrast, concentrations in the spore-only control steadily decreased to 220 ± 27 cells ml^-1^, despite the same initial concentration as infected cultures (Fig. 1B). Percent of infected hosts estimated via flow cytometry peaked at ∼40% on day 3 (Fig. S2).

**Figure 1:**
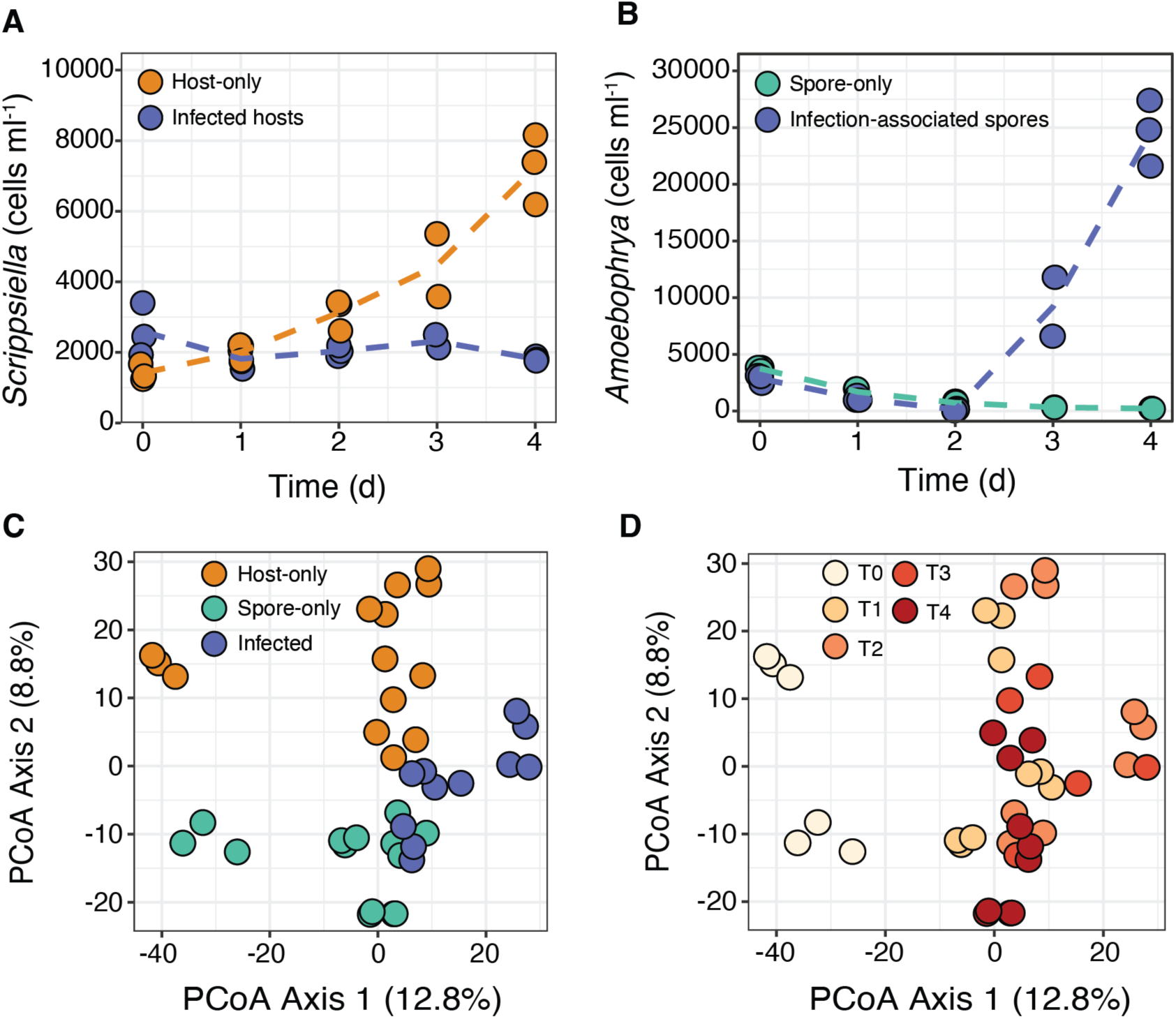
Infection dynamics and changes in exometabolites during *Amoebophrya* sp. infection of *Scrippsiella acuminata*. **(A)** Concentration of *S. acuminata* cells in host-only control and infected cultures over the 4-d infection cycle. **(B)** Concentration of *Amoebophrya* sp. spores in spore-only cultures and associated with the corresponding infected cultures. Host- and spore-only controls were maintained in separate bottles, and all treatments were sampled in triplicate except on day 3. Dashed lines represent treatment means and points are biological replicates. **(C-D)** Principal coordinates analysis (PCoA) based on Euclidean distances of centered and scaled metabolite feature intensities measured by untargeted metabolomics. The same ordination plot is shown but distinguished by treatment (**C**) or time of infection (**D**). T0 (time zero) to T4 reflects days 0-4 of the experiment. Infected bottles were not sampled at T0 for LC-MS, as they reflected a mix of host and spore metabolites that likely overlapped with chemical signatures in the T0 controls.

### Infection-enriched exometabolites

Untargeted LC-MS detected 2456 metabolite features, of which 2414 remained following quality control and data curation. Exometabolite composition varied significantly over time (PERMANOVA *R*² = 0.30, *P*-value < 0.001) and showed a significant treatment x time interaction (*R*² = 0.23, *P*-value < 0.001). Host- and spore-only metabolites were more distinct from each other in the ordination, while infected samples were generally more intermediate between the two controls (Fig. 1C).

Temporal changes were apparent across all treatments, with infected samples showing greater overlap with spore-only controls on day 4 (Fig. 1B-D). Despite shifts in exometabolite composition, bulk DOC concentrations were similar among treatments and did not change significantly over time (Table S4).

Of the 2414 curated features, 185 were significantly enriched (adjusted *P*-values < 0.05) in the infected cultures relative to both controls, whereas 14 features were depleted during infection (Fig. 2A). In contrast, comparatively few metabolites were uniquely associated with host-only (20 features) or spore-only (3 features) treatments (Fig. 2A).

**Figure 2:**
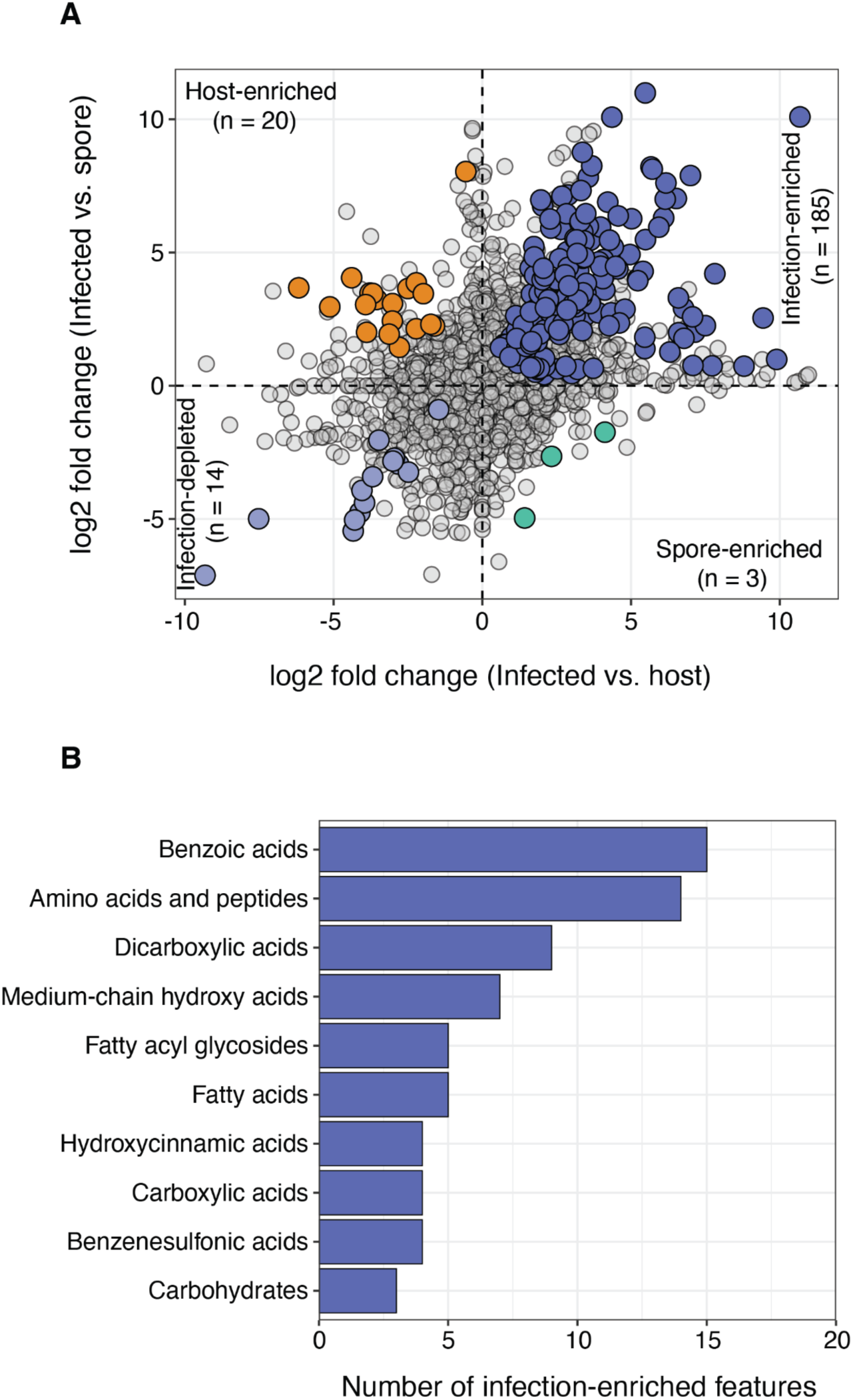
Differential metabolite responses during *Amoebophrya* sp. infection and characterization of infection-enriched metabolite features. **(A)** Quadrant plot comparing the differential abundance of individual extracellular metabolite features in infected cultures relative to the two biological control treatments. The x-axis shows the log2 fold change for infected vs. host-only cultures, with positive values indicating higher abundance in infected cultures and negative values indicating higher abundance in host-only cultures. The y-axis shows the log2 fold change for infected vs. spore-only cultures, with positive values indicating higher abundance in infected cultures and negative indicating higher abundance in spore-only cultures. Differential abundance was tested using *limma*, with treatment and time included in the model. Repeated measurements from the same culture were accounted for. Only T1-T4 samples were included so that all treatments were compared over the same sampling period. Features were assigned to enriched or depleted categories only when they differed significantly from both controls and in the same direction (BH-adjusted *P*-values < 0.05). Infection-enriched features were more abundant in infected cultures vs. both controls (upper right), whereas infection-depleted features were less abundant (lower left). Host-enriched features were more abundant in host-only vs. infected and spore-only cultures (upper left), and spore-enriched features were more abundant in spore-only than in infected and host-only cultures (lower right). Features not meeting these criteria are in gray. **(B)** Chemical characterization of infection-enriched metabolites using SIRIUS/CANOPUS. Bars show the ten most frequently assigned CANOPUS subclass assignments among infection-enriched features with subclass posterior probabilities ≥0.5. CANOPUS assignments for all treatments are provided in Table S5.

Of the 185 infection-enriched features, 116 received ClassyFire subclass assignments in SIRIUS with CANOPUS probability scores ≥0.5 (Table S5). Benzoic acids were most abundant (15 features), followed by amino acids and peptides (14), dicarboxylic acids (9), medium-chain hydroxy acids (7), fatty acyl glycosides (5), and fatty acids (5) (Fig. 2B). Fewer compounds were annotated within infection-depleted (8 features) and host-enriched (14) treatments (Table S5).

### Bacterial responses to labile DOM

Bacterial composition via 16S rRNA gene sequencing varied significantly over the 48-h incubation period (PERMANOVA *R*² = 0.26, *P*-value < 0.001) and for the treatment x time interaction (*R*² = 0.21, *P*-value < 0.001), with communities following distinct temporal patterns among DOM treatments (Fig. 3A). Experimental communities diverged from the initial bacterial assemblage (Fig. 3A). Ordination of RNA data collected at 48 h also revealed separation of bacterial communities exposed to host- and infection-derived DOM (Fig. 3B). Shannon index exhibited a significant treatment x time interaction (linear mixed effects, *P*-value < 0.001), declining over time only in the infection-derived DOM treatment (Fig. S3). In contrast, richness showed no consistent temporal response and remained largely unchanged across treatments (Fig. S3).

**Figure 3:**
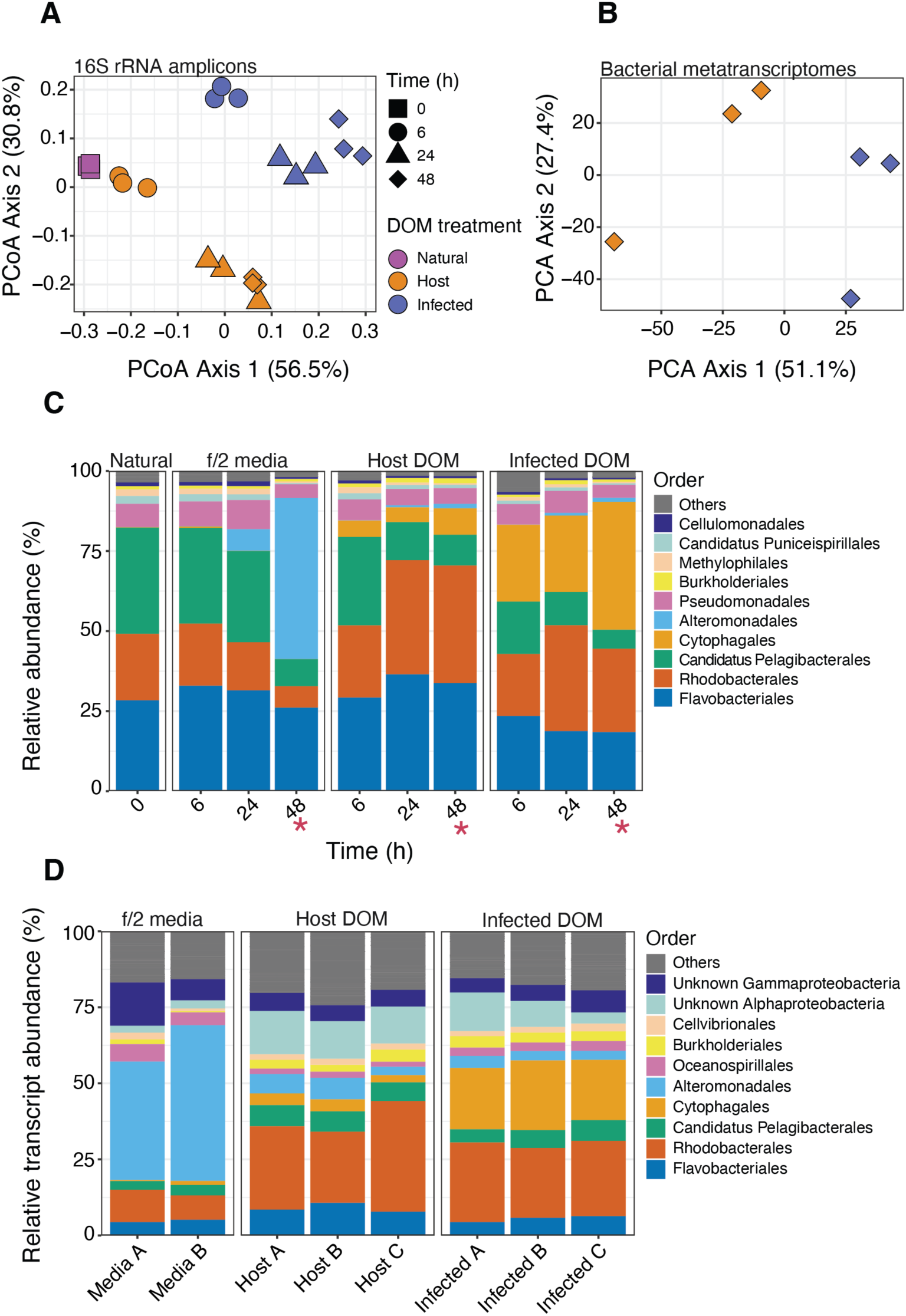
Coastal bacterial community and transcriptional responses to dissolved organic matter (DOM) released during parasite infection. **(A)** PCoA based on Bray-Curtis dissimilarities of bacterial communities determined from 16S rRNA gene sequencing at 6, 24, and 48 h for host-only vs. infected DOM. The natural community was also sequenced as a baseline at the start of the experiment (time zero). **(B)** PCA of variance-stabilized bacterial transcript abundances from metatranscriptomes collected after 48 h of incubation with host-only or infected DOM. Culture blanks were excluded from ordination to better visualize differences in treatment clustering. See Fig. S8 for PCA with blanks included. **(C)** Relative abundance of the ten most abundant bacterial orders inferred from 16S rRNA sequencing and taxonomically assigned using SILVA (v144). Bars represent the mean relative abundance of biological triplicates, and all remaining orders were grouped as “Others.” Asterisks indicate the 48-h incubation time point corresponding to the metatranscriptomic samples in panel D. **(D)** Relative transcript abundance (TPM) of the ten most abundant bacterial orders identified from RNA data and taxonomically assigned using Kaiju. Bars represent replicate bottles, and all remaining orders were grouped as “Others.” Leptospirales accounted for <1% of total RNA reads and were therefore grouped within “Others” in panel D. When possible, color codes were matched for the same taxa groups in bar plots.

The initial bacterial community was dominated by Candidatus Pelagibacterales, Rhodobacterales, and Flavobacteriales (Fig. 3C). Incubation with f/2 media filtrate resulted in modest taxonomic changes, though Alteromonadales increased in relative abundance after 24-48 h. Exposure to host- and infection-derived DOM led to more pronounced shifts in the bacterial community, including increased relative abundance of Rhodobacterales and Cytophagales, the latter responding more rapidly (∼6 h) to infection-derived DOM and making up ∼40% of the community after 48 h (Fig. 3C).

Similar taxonomic profiles were observed from metatranscriptomes (Fig. 3D). For instance, Alteromonadales contributed a greater proportion of transcripts in the media, Rhodobacterales dominated transcriptional activity for host- and infection-derived DOM, and Cytophagales-associated transcripts reached peak relative abundance in infection-derived DOM (Fig. 3D). Bulk heterotrophic bacteria concentrations increased over time and reached similar concentrations in the host- and infection-derived treatments, both ∼2.5-fold greater than the media after 48 h (Fig. S4).

### Community-wide transcriptional responses

RNA sequencing generated ∼455 million paired-end reads across eight samples. Following quality filtering, rRNA removal, and coassembly, reads were assembled into a reference metatranscriptome comprising ∼1.6 million contigs, with high read mapping percentages (89-96%) to the coassembly (Table S3). Taxonomic assignments were obtained for 56% of contigs. Overall, 1391 contigs were enriched in bacterial communities exposed to infection-derived DOM, while 899 contigs were enriched in the host-derived DOM treatment (adjusted *P*-values < 0.001; Fig. 4A). Contigs enriched in infection-derived DOM were largely assigned to Leptospirales (64%), though this group represented a comparatively small fraction (<1%) of total RNA reads (Fig. 4B; Fig. 5). In contrast, Cytophagales and Oceanospirillales were more prominent in the overall metatranscriptome but contributed a smaller share of infection-associated differentially abundant contigs (Fig. 4B; Fig. 5). Contigs enriched in host-derived DOM were dominated by Flavobacteriales and Alteromonadales (Fig. 5; Fig. S5).

**Figure 4:**
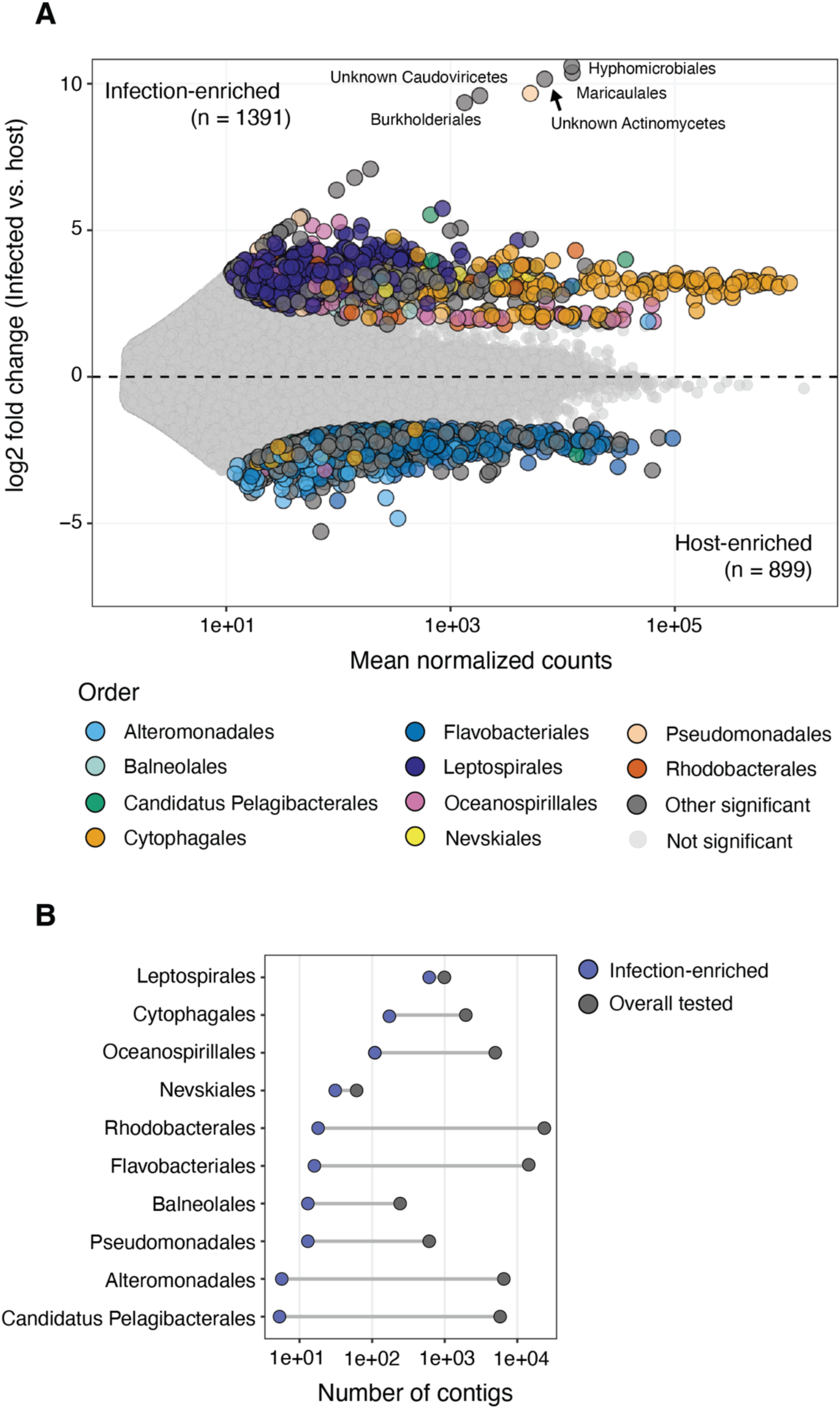
Differential transcriptional responses of natural bacterial communities exposed to infected- or host-derived DOM. **(A)** MA plot showing differential transcript abundance between bacterial communities exposed to infection- and host-derived DOM after 48 h of incubation. Shrunken log2 fold changes were estimated using DESeq2, with positive values indicating contigs enriched in infection-derived DOM and negative values indicating contigs enriched in host-derived DOM. Significant contigs (adjusted *P*-values < 0.001) are colored based on the ten most abundant orders among differentially expressed contigs, whereas significant contigs assigned to less abundant orders are in dark gray. Non-significant contigs are in light gray. The five most strongly upregulated taxa in the infection-derived DOM are labeled at the lowest taxonomic level assigned by Kaiju. **(B)** Dumbbell plot summarizing the number of contigs assigned to each major bacterial order compared to the subset of contigs significantly enriched in infection-derived DOM (from panel **A**). Gray circles represent the total number of contigs assigned to each order, while purple circles indicate the number of contigs significantly upregulated following exposure to infection-derived DOM. Shorter connecting lines indicate bacterial orders in which a relatively large proportion of annotated contigs in that group were enriched. Orders are ranked by number of infection-enriched contigs. A similar plot for host-derived DOM is shown in Fig. S5.

**Figure 5:**
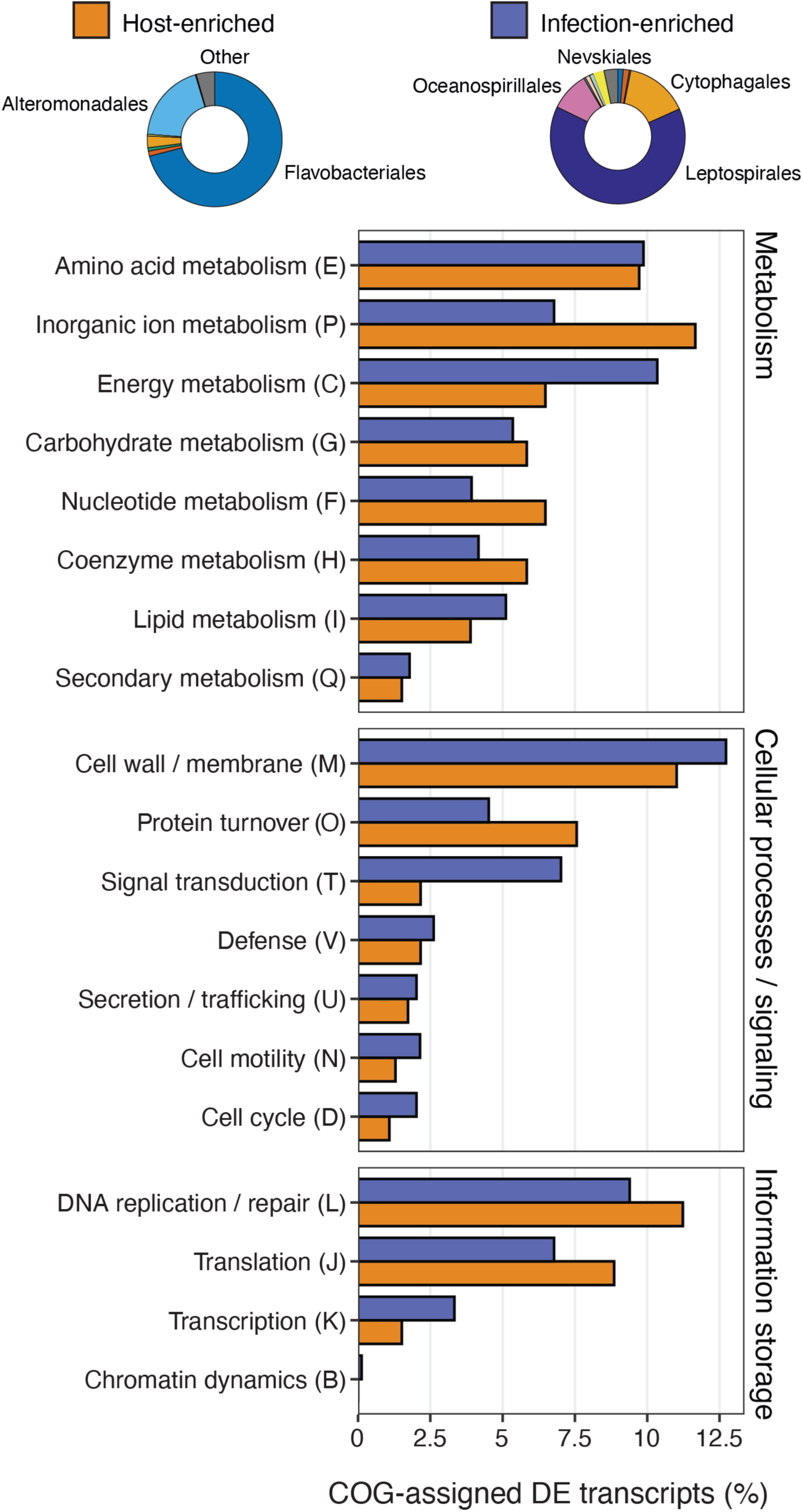
Functional composition of bacterial contigs differentially expressed following exposure to infection- or host-derived DOM. Composition of significant differentially expressed contigs are shown as donut plots, illustrating the dominant bacterial orders contributing to these transcript sets. Significant differentially expressed (DE) contigs (adjusted *P*-values < 0.001) with single Cluster of Orthologous Groups (COG) assignments were classified into predicted functional categories. Horizontal bars show the relative proportion of host-enriched (n = 463), and infection-enriched (n = 841) contigs assigned to each COG category. COGs are grouped into the major functional classes of metabolism, cellular processes and signaling, and information storage and processing. Poorly characterized COG categories (R = general function prediction only; and S = function unknown) were excluded from the functional comparison. A complete list of significant contigs and their COG assignments is provided in Table S6.

The relative distribution of COG categories was similar between host- and infection-enriched contig sets (Fig. 5). However, relative to host-only, the infection-enriched set contained a greater proportion of contigs assigned to energy production and conversion (COG letter C), signal transduction mechanisms (T), cell wall/membrane biogenesis (M), lipid transport and metabolism (I), cell motility (N), and transcription (K). In contrast, COGs more strongly represented in the host-enriched set included inorganic ion transport and metabolism (P), nucleotide metabolism (F), protein turnover and chaperones (O), and translation (J) (Fig. 5; Table S6).

We further examined the most differentially expressed contigs within COG categories more highly represented in the infection-associated response (COGs C, T, and M). Major COG C and T contigs were primarily associated with Leptospirales (Fig. S6), whereas COG M was distributed more broadly across Leptospirales, Cytophagales, Oceanospirillales, and Rhodobacterales (Fig. S7). Major COG C responses included functions associated with central carbon and energy metabolism, including pyruvate dehydrogenase (*pdhB*), citrate synthase (*gltA*), acyl-CoA dehydrogenases, electron-transfer flavoprotein (*etfA*), and other oxidoreductases (Fig. S6). COG T responses were dominated by sensory and regulatory functions, such as histidine kinases (e.g., *pdtaS*), PAS-associated proteins, CheY-like receiver domains, sigma54 response regulators, anti-sigma factor proteins (*rsbV* and *ttg2E*), and cyclic nucleotide-binding proteins (Fig. S6). COG M responses included functions like peptidoglycan ligase (*murE*), lipid A modification (*lpxC*), OmpA-family proteins, and BCCT (*opuD*) and ABC (*lolC*) transporters (Fig. S7).

## Discussion

### Parasite infection restructures phytoplankton-derived DOM

Syndiniales are persistent members of marine microbial communities and infect a wide range of phytoplankton hosts [7, 11]. Although protist parasites are expected to fuel bacterial recycling through host infection and lysis [28, 56], their influence on the composition and processing of phytoplankton-derived DOM has not been explicitly investigated. In the *Amoebophrya*-*Scrippsiella* system examined here, infection altered the extracellular metabolite pool over 4 days. Infection-associated features were mostly enriched and included amino acids and peptides, benzoic acids, dicarboxylic acids, other organic acids, and lipid-related compounds. As these features were identified relative to both host- and spore-only controls, they likely reflect changes that emerged from infection and not compounds that were characteristic of either microbial group alone. While the broad metabolite classifications made in our study do not resolve the source or fate of individual compounds, the enrichment of extracellular features demonstrates that infection restructured host-derived DOM.

This restructuring is consistent with the intracellular development of *Amoebophrya* spp. within *Scrippsiella acuminata*. The parasite invades the host nucleus and rapidly increases in volume (∼200 fold), consuming nutrient-rich host chromosomes [20]. Host plastids and other energy-producing organelles remain functional through much of infection, allowing photosynthesis and carbon fixation to continue while the parasite exploits host resources [19, 20]. Host sugar reserves also decline, and lipid droplets increase during intracellular development [20], indicating redistribution of host carbon and nutrients before lysis. Therefore, DOM released during infection likely reflects a combination of altered host metabolism, parasite resource acquisition, degradation of cellular material, and cell lysis. This may explain why our infected samples exhibited an intermediate exometabolite composition between host and spore controls, consistent with integration of host- and parasite-derived material.

Changes in exometabolite composition were not accompanied by significant differences in bulk DOC among treatments. Bulk DOC integrates a chemically heterogeneous pool of organic material and may mask changes that occur among rapidly utilized labile metabolites, including amino acids, sugars, carboxylic acids, polyamines, and nucleosides [2, 57, 58]. Our cultures were non-axenic, and associated bacteria likely consumed metabolites released during infection or produced additional compounds as conditions changed. Host- and spore-only controls helped account for baseline cultures and their microbiomes but could not distinguish parasite- or host-derived compounds from bacterial products. Thus, the infected exometabolome likely reflected both infection-associated material and subsequent microbial transformation.

Despite these complexities, the restructuring of host DOM during *Amoebophrya* spp. infection has clear parallels with viral lytic infection. It is well understood that intracellular modification of host metabolism by viruses can restructure the composition of DOM released upon lysis [59, 60]. Viral infection of phytoplankton releases labile DOM enriched in amino acids and peptides, carbohydrates, lipids, nucleic acids, and other cellular compounds [61–65], several of which overlap with broad compound classes enriched in our infection-derived filtrate. In addition, viral infection produces DOM that is distinct from normal exudation and other forms of mechanical disruption [23]. Infection by *Amoebophrya* spp. differs mechanistically from viral lysis, mainly in the fact that host resources are routed to parasite biomass production [20]. Even so, our results show that like viral dynamics, infection by *Amoebophrya* sp. transforms host material and likely alters the composition of DOM available to bacteria.

### Infection-derived DOM drives bacterial diversity and metabolism

Host- and infection-derived filtrates supported bacterial growth, yielding concentrations ∼2.5-fold greater than in the media control after 48 h. This indicated that both biological DOM sources contained bioavailable carbon substrates. However, infection-derived DOM produced a stronger restructuring of the bacterial community, including declining Shannon diversity, a rapid increase in Cytophagales relative abundance, and distinct community and endpoint metatranscriptomic profiles. Alteromonadales increased primarily in the media control after 48 h, consistent with known opportunistic responses of *Alteromonas* to phytoplankton lysates [66] and zooplankton excreta [24]. In contrast, Cytophagales, Rhodobacterales, and Flavobacteriales were more characteristic of the biological DOM treatments examined here, implying that DOM composition selected for distinct bacterial taxa beyond a general incubation response.

These taxon-specific responses are consistent with differences in bacterial use of phytoplankton-derived carbon [25, 67, 68]. Rhodobacterales and other Alphaproteobacteria often compete effectively for low-molecular-weight compounds (e.g., amino acids), whereas members of Bacteroidota, including Cytophagales and Flavobacteriales, are frequently associated with the breakdown and uptake of algal proteins, polysaccharides, and other complex substrates [67–71]. Bloom-associated Bacteroidota can rapidly exploit soluble algal glycans and other readily available components of phytoplankton DOM [67, 72], and bacterial communities respond differently to phytoplankton lysates compared with normal exudates [73]. The increase of Cytophagales within 6 h of exposure to infection-derived filtrate may reflect rapid selection to this DOM source, though our metabolomics cannot identify which compounds supported this response. Cytophagales remained prominent at 48 h, by which time the supplied DOM was likely modified through processes like substrate consumption, hydrolysis, bacterial transformation, and cross-feeding [74]. Similar succession occurs during phytoplankton blooms, where bacterial groups shift resource-acquisition and other functional strategies with changing DOM [75–79]. As such, our endpoint metatranscriptomes likely captured an evolved bacteria-DOM interaction and not the initial response to the supplied filtrate.

A disproportionate share of the community-level differential response was associated with Leptospirales, a lineage that includes environmentally persistent taxa and pathogenic *Leptospira* [80]. Although Leptospirales accounted for <1% of RNA reads, they contributed strongly to infection-associated differential transcript abundance, consistent with evidence that overall community representation and microbial activity can be decoupled in marine bacteria [81, 82]. As these analyses were conducted at the community level, the strong contribution of Leptospirales to gene expression may reflect shifts in community composition, changes in transcriptional activity, or both. Pathogenic *Leptospira* can persist in aquatic environments without net population growth, in part by consuming long-chain fatty acids as carbon and energy sources [83]. Thus, the prominence of Leptospirales-associated transcripts in infection-derived DOM may reflect selection or stimulation of a rare background population by substrates released during infection. However, our data cannot determine whether specific functions were induced within Leptospirales and/or identify compounds underlying this response.

The broader metatranscriptomic response indicated functional differences between bacterial communities exposed to host- and infection-derived DOM. Infection-associated contigs had greater proportional representation of energy production and conversion, signal transduction, cell wall and membrane biogenesis, lipid metabolism, and motility.

These functions are in line with those observed previously by bacteria during phytoplankton blooms or DOM amendments, including shifts in genes involved in carbohydrate and lipid metabolism, carbon transport, two-component sensing, chemotaxis, and motility [76, 84, 85]. Coastal bacterioplankton also commonly express transport systems for carboxylic acids, compatible solutes, lipids, and other labile substrates [58, 86]. Consistent with these patterns, contigs more highly expressed within infection-derived DOM included functions involved in central and fatty-acid metabolism (pyruvate and acyl-CoA dehydrogenases), environmental sensing (histidine kinases and PAS-associated proteins), and membrane transport (ABC and BCCT systems). Together, this suggests that DOM from parasitic infection elicited a recognizable coastal bacterial response involving substrate sensing, resource acquisition, and metabolism.

### Protist parasitism connects mortality to microbial carbon cycling

Our results show that intracellular protist infection can alter the chemical composition of phytoplankton-derived DOM and restructure the bacterial communities that process it, linking parasite-mediated mortality to microbial carbon cycling. These effects occurred without a detectable increase in bulk DOC, indicating that infection altered the composition and processing of dissolved material and not necessarily the total amount of carbon present. *Amoebophrya* spp. infection resembles viral lytic infection. Both involve intracellular infection that can modify host physiology and release chemically transformed DOM to heterotrophic microbes [56, 59]. However, protist parasitism differs in how host biomass is partitioned. *Amoebophrya* spp. convert nearly half of host biomass into spores [27, 28], while remaining material can enter labile DOM pools [56]. This differs from grazing, which transfers phytoplankton carbon to higher trophic levels [87], and from other protist parasites, like chytrid fungi, that exploit host resources externally [88, 89]. Although we did not quantify carbon partitioning, the dissolved fraction generated during infection and lysis was chemically altered relative to host exudates and elicited distinct bacterial taxonomic and transcriptional responses.

These pathways are important to consider because Syndiniales are widespread, often representing a large fraction of protistan sequences in marine communities [7, 8] and infecting diverse hosts [11, 12]. Protist parasites have also been linked to carbon export and the biological carbon pump [90, 91], with environmental changes potentially altering infection dynamics and carbon fluxes [92]. Yet, parasite-mediated mortality is rarely incorporated into ocean carbon budgets or ecosystem models. Amplicon surveys can reveal parasite distributions and potential host associations but provide limited information on how infected-host carbon is partitioned among parasite biomass, dissolved metabolites, bacterial production and respiration, and particulate material.

Resolving these pathways will require field observations, controlled host-parasite experiments, stable-isotope tracing and other targeted approaches, and time-resolved genomics in the lab and field. Ultimately, understanding how protist parasitism alters and redirects host carbon will be important to determine its contribution to microbial food webs and ocean biogeochemistry.

## Acknowledgments

We thank Sara Smith, Leandra Bryant, and Braden Foulks for their assistance with laboratory and field sampling associated with this project. We also thank Laura Gray for her help with data management. We acknowledge the genomics services performed in the Genomics Core at Michigan State University, as well as assistance with LC-MS via the University Instrumentation Center at the University of New Hampshire. We thank the Georgia Advanced Computing Resource Center at the University of Georgia for providing computational resources that contributed to the metatranscriptomics processing and results.

## Author contributions

S.R.A., E.L.H., and K.L.P. designed the research; S.R.A., E.L.H., and P.F.P. performed experiments; S.R.A. analyzed the data; K.L.P. and N.R.C. provided guidance on methodology; S.R.A. and E.L.H. wrote the paper; all authors provided edits.

## Data availability

R scripts used for data processing and analysis are available on GitHub (https://github.com/sra34/parasite-omics). Large data files supporting this study, including metatranscriptomic quantification files, taxonomic and functional annotation tables, 16S rRNA amplicon QIIME 2 artifacts, and LC-MS project files, have been archived on Zenodo (https://doi.org/10.5281/zenodo.24591770). Untargeted metabolomics data are deposited in MetaboLights under accession MTBLS11219. Raw 16S rRNA amplicon and metatranscriptomic sequence data are deposited in the NCBI Sequence Read Archive under BioProject PRJNA1492030. Cell concentration data from flow cytometry and associated metadata are available through the Biological and Chemical Oceanography Data Management Office (BCO-DMO) under dataset accessions 962727 and 962736.

