## Supplementary material for "Protist parasite infection alters phytoplankton-derived metabolites and restructures coastal bacterial communities": SI Material

**Email:** sean.anderson@uga.edu


**This PDF file includes:**

Additional methods and references
Figures S1-S8
Legends for Tables S1-S6

Other supplementary materials for this manuscript include the following:

Table S1
Table S2
Table S3
Table S4
Table S5
Table S6

### Additional methods

#### *Estimation of host infection via flow cytometry*

To provide an estimate of infection prevalence (% of hosts infected) during the culture experiment, 1.8 ml aliquots from infected bottles were fixed with 1% glutaraldehyde, stored at 4°C, and analyzed on a Sony SH800Z sorting flow cytometer (Sony) within 4-6 months of collection. *Amoebophrya* spp. emits natural green autofluorescence under blue-violet excitation, which can be used to distinguish intracellular infection from uninfected host cells [1, 2]. Host populations were first identified using forward scatter and red chlorophyll fluorescence, and likely infected cells were distinguished by increased green fluorescence relative to healthy *Scrippsiella acuminata*. These populations also tended to exhibit greater forward scatter. Cell counts within predefined healthy and infected-host gates were used to provide a conservative estimate of the percentage of hosts infected on each sampling day.

#### *Bulk dissolved organic carbon measurements*

Bulk DOC samples (40 ml) were filtered per treatment bottle at each time point through pre-combusted GF/F filters and stored in HDPE plastic bottles at -20°C prior to analysis. DOC samples were analyzed using high temperature combustion [3] on a TOC-V analyzer (Shimadzu) at the University of New Hampshire (UNH) Water Quality Analysis Laboratory.

#### *Solid-phase extraction and LC-MS analysis*

Solid-phase extraction followed established methods [4, 5]. Approximately 250 ml from each treatment bottle was gently filtered through a 0.2 µm, 47 mm polycarbonate filter to remove cellular biomass. Filtrate was then transferred to glass Erlenmeyer flasks and acidified with 650 µl of 100% HCl to pH 2-3. Flasks were weighed before and after extraction to determine the volume passed through each cartridge for subsequent normalization. Acidified filtrate was passed through acid-washed tubing and HyperSep C18 PPL cartridges (500 mg/6 ml; Thermo Scientific) under gentle vacuum filtration. Cartridges were conditioned with 6 ml of 100% HPLC-grade methanol followed by 2-3 rinses with 6 ml of ultrapure Milli-Q water [4, 6] before loading filtrate. Following extraction, cartridges were rinsed with Milli-Q water, wrapped in combusted aluminum foil, and stored at -80°C.

Cartridges were thawed and rinsed with four volumes of 0.01 M HCl and metabolites were eluted into combusted 20 ml amber glass vials with 6 ml of 100% methanol [5]. Extracts were stored at -20°C. Prior to LC-MS, methanol extracts were nearly dried via vacuum centrifuge on a Savant SPD1010 SpeedVac Concentrator (Thermo Scientific). Concentrated extracts were resuspended in 1 ml of 95:5 Milli-Q water:acetonitrile, vortexed, and amended with deuterated biotin at a final concentration of 0.05 mg $ml^{-1}$ as an internal standard [5]. For each sample, 625 µl were transferred to a 2 ml amber vial. An aliquot of each sample (5 µl) was also transferred to a ‘pooled’ sample, which was used as a technical quality control to measure instrument drift over the course of the LC-MS run [4]. Resuspended extracts were stored at -20°C and run on the mass spectrometer within 4-6 months.

Untargeted metabolomics was performed at the UNH University Instrumentation Center using a Vanquish UHPLC coupled to an Orbitrap Exploris 120 mass spectrometer (Thermo Scientific). Data-dependent MS/MS data were acquired in the Orbitrap analyzer using higher energy collisional dissociation with a normalized collision energy of 35%. A Waters XSelect Premier HSS T3 column (2.1 x 150 mm, 2.5 µm), equipped with a VanGuard FIT pre-column, was used on the instrument for reversed phase chromatographic separation at 40°C. The column was eluted at 0.5 ml $min^{-1}$ with a combination of solvents: A) 0.1% formic acid in water and B) 0.1% formic acid in acetonitrile. The chromatographic gradient included the following: 1% B (3 min), 15% B (3-6 min), 50% B (6-10.5 min), 95% B (10.5-15 min), 95% B (16.5 min). The column was washed and re-equilibrated with 1% B (8.5 min) between injections. Individual autosampler injections (15 µl each) were taken for negative ion mode analyses. Three separate pooled samples were injected throughout the run. Samples were run in a random order. Data collection began at 1.5 min to account for flushing of the divert valve. Instrument controls (acetonitrile and mobile phase blanks) were included.

Raw MS1 and MS2 files were converted to mzML, centroided, and trimmed to 19 min using msConvert [7]. Peak detection and alignment were performed in MZmine v4.9.14 using the mzwizard workflow [8]. Parameters were optimized for Orbitrap data, including noise factors of 10 for MS1 and 2.5 for MS2, a minimum feature height of $5 \times 10^5$, approximate feature full width at half maximum of 0.06 min, a maximum of 10 peaks per chromatogram, and a minimum of five consecutive scans. Milli-Q, acetonitrile, and mobile-phase controls were subtracted from experimental samples following feature detection. MZmine files are available on Zenodo (https://zenodo.org/records/24591770).

##### *Environmental conditions for bacterial-DOM incubations*

Surface seawater used to establish the natural bacterial community for bottle incubations was collected from the UNH Coastal Marine Laboratory pier near the mouth of Portsmouth Harbor (New Castle, NH) at high tide on 4 June 2024. Environmental conditions at the time of collection were measured with a YSI, which included surface temperature (15.1°C), dissolved oxygen (7.3 mg $l^{-1}$), salinity (29.05), and pH (8.14). Total water depth at this location was ~13 m at high tide.

Triplicate samples (1.8 ml) were collected from all bottles and time points for flow cytometry. Samples were preserved in 1% glutaraldehyde and run on a Guava flow cytometer within 4 months of collection using SYBR stain. Bulk heterotrophic bacteria were distinguished from pre-defined gates based on plots of forward scatter vs. green fluorescence (512 nm), which reflected the binding of double-stranded DNA to the SYBR Green dye that emits fluorescence upon blue light excitation.

##### ***16S rRNA PCR conditions***

The V4-V5 region of the 16S rRNA gene was amplified using the universal 515F-Y (5′-GTGYCAGCMGCCGCGGTAA-3′) and 926R (5′-CCGYCAATTYMTTTRAGTTT-3′) primers [9]. Primers were appended with Fluidigm common oligos CS1 forward (CS1-TS-F: 5′-ACACTGACGACATGGTTCTACA-3′) and CS2 reverse (CS2-TS-R: 5′-TACGGTAGCAGAGACTTGGTCT-3′) fused to their 5′ ends, allowing for dual indexes to be added in a second PCR step. The following conditions were used for the first PCR: initial denaturation at 95℃ for 2 min, 25 cycles of 95℃ for 45 s, 50℃ for 45 s, and 68℃ for 90 s, followed by a final elongation step of 68℃ for 5 min [9]. PCR reactions (13 µl) were run in triplicate with 1 µl of target DNA, 0.375 µl of each primer (10 µM), 6.25 µl of molecular-grade water, and 5 µl of AmpliTaq Gold 360 Master Mix (Thermo Fisher). PCR products were pooled and run on a 2% agarose gel to confirm amplification.

### Supplementary Figures

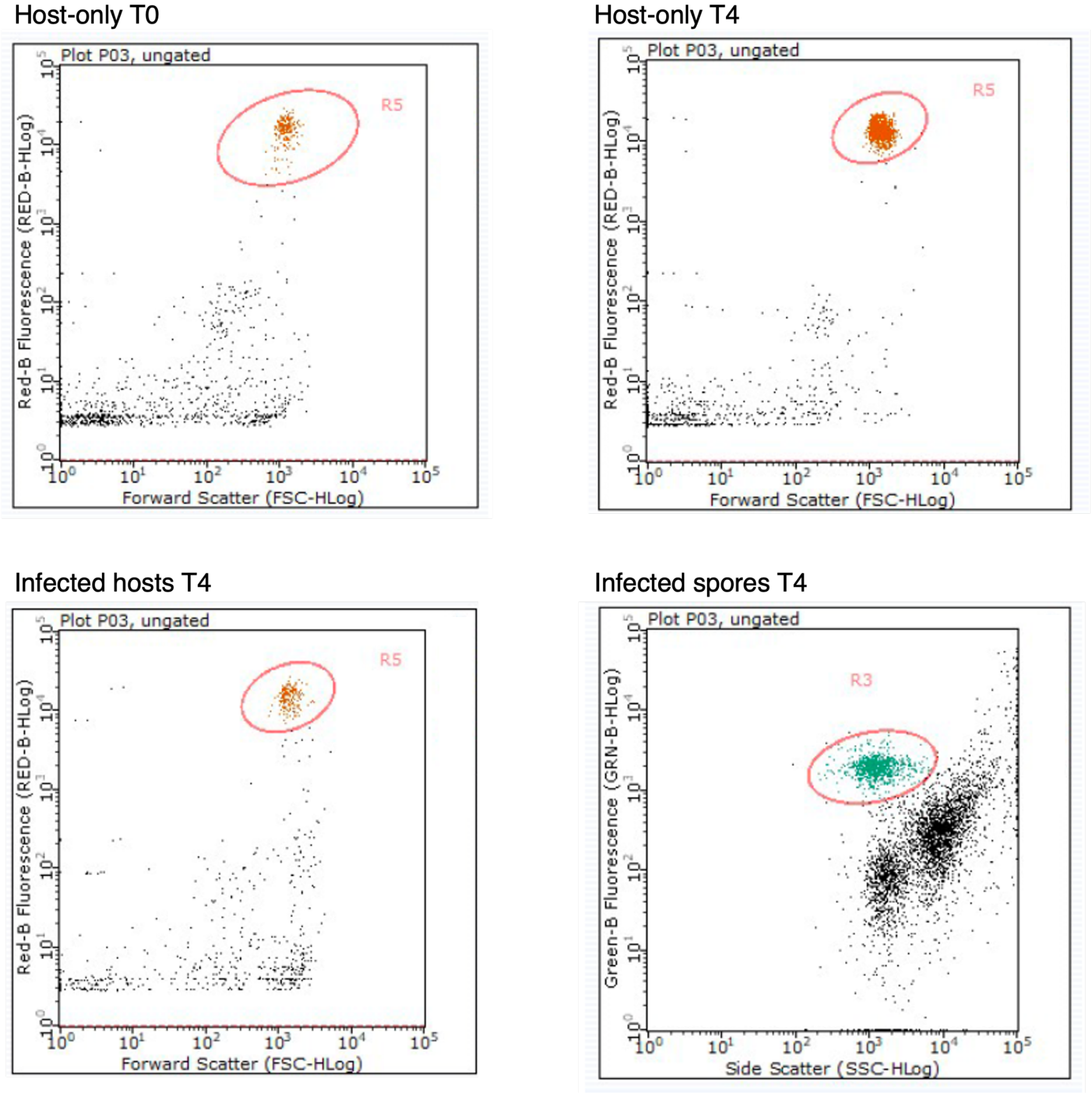


**Figure S1.** Representative flow cytograms showing *Scrippsiella acuminata* host cells and *Amoebophrya* sp. dinospores across selected treatments and time points during the infection experiment. Host examples include host-only cultures at time zero and after 4 d, together with infected cultures after 4 d. Host cells were analyzed live on a Guava flow cytometer and identified using red chlorophyll fluorescence and forward scatter; representative host gates are shown. Spores were stained with SYBR Green and identified using green fluorescence together with forward- and side-scatter characteristics. The spore cytogram shown here on day 4 displays green fluorescence vs. side scatter. Additional details are provided in the Materials and Methods.

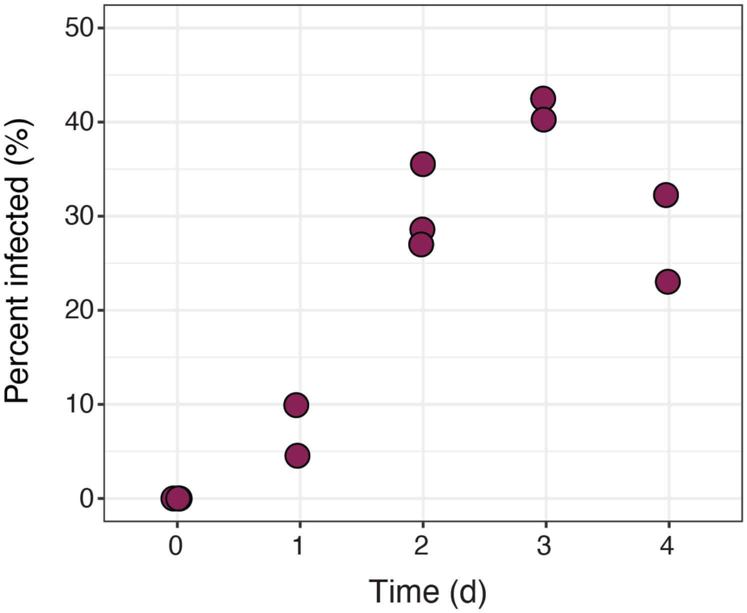


**Figure S2.** Percent of *Scrippsiella acuminata* infected by *Amoebophrya* sp. over the 4-d infection cycle. Infected and uninfected hosts were conservatively estimated via flow cytometry based on forward scatter and fluorescence signals, with likely infected host cells distinguished from healthy cells by higher FSC and natural green autofluorescence from parasites.

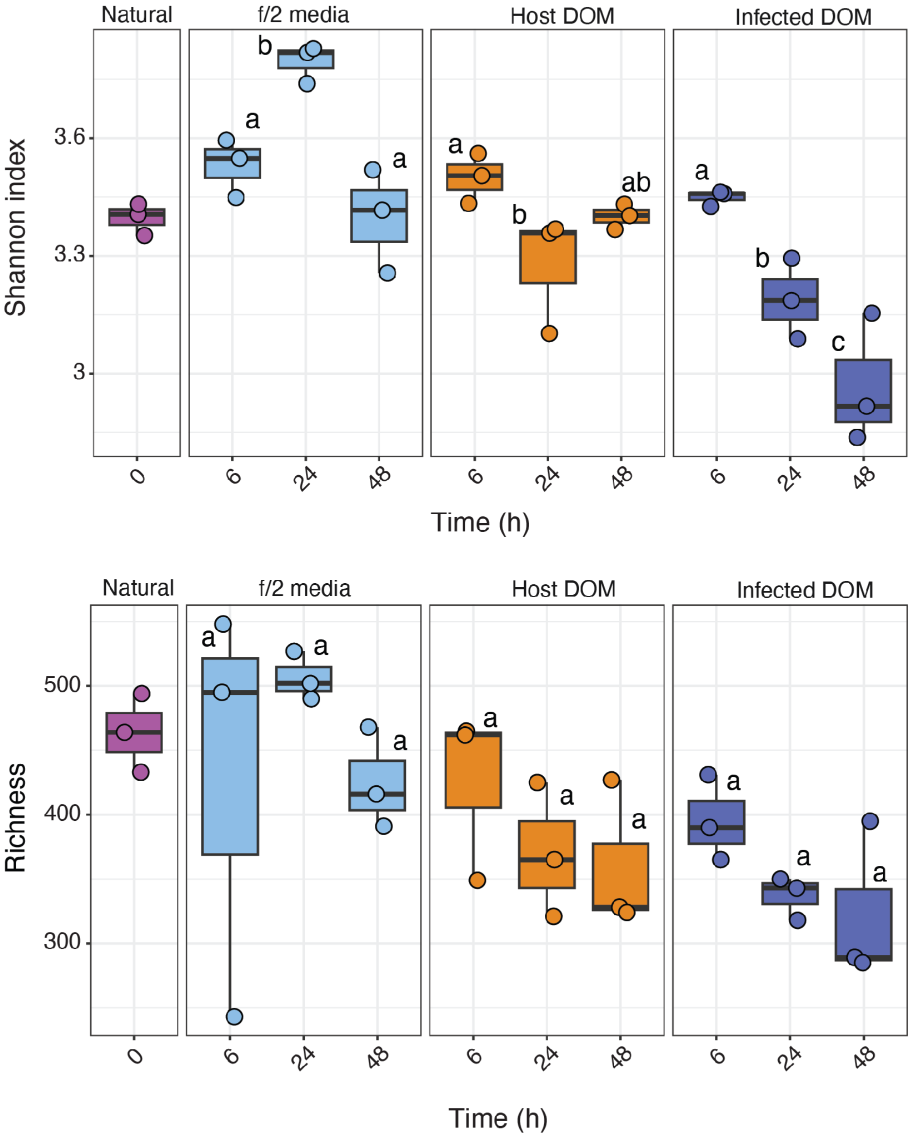


**Figure S3.** Shannon diversity index (top) and richness (# of ASVs; bottom) for bacterial samples that were exposed to f/2 culture media, host DOM, or infection-derived DOM. Bottles were incubated for 48 h. A natural community was sequenced as an initial reference point. Boxplots display median values (horizontal line), with boundaries representing the interquartile ranges (IQR 25-75%) and whiskers extending to 1.5 x the IQR. Points are shown and reflect DNA samples from triplicate bottles. Letters indicate significant differences among sampling times within each treatment based on Tukey-adjusted pairwise comparisons following linear mixed-effects models.

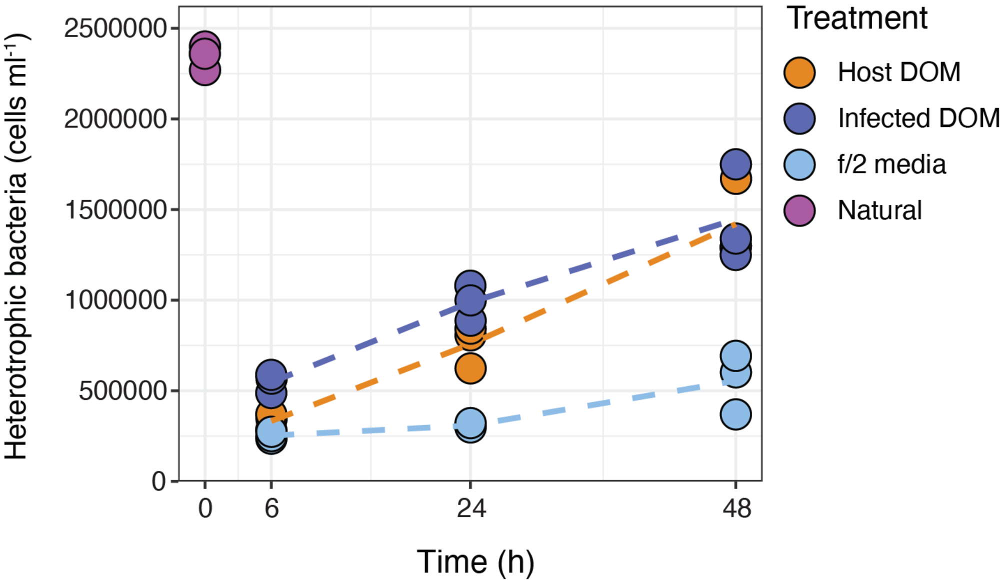


**Figure S4.** Concentrations of bulk heterotrophic bacteria over time in coastal bacterial communities exposed to host DOM, infected DOM, and f/2 culture media (control treatment). The natural community was sampled at time zero as a point of reference. The decrease in concentration at 6 h resulted from dilution of coastal seawater with the respective filtrates at the start of the experiment. Dashed lines represent treatment means, and points are biological replicates. Concentrations were measured via flow cytometry of SYBR-green stained samples.

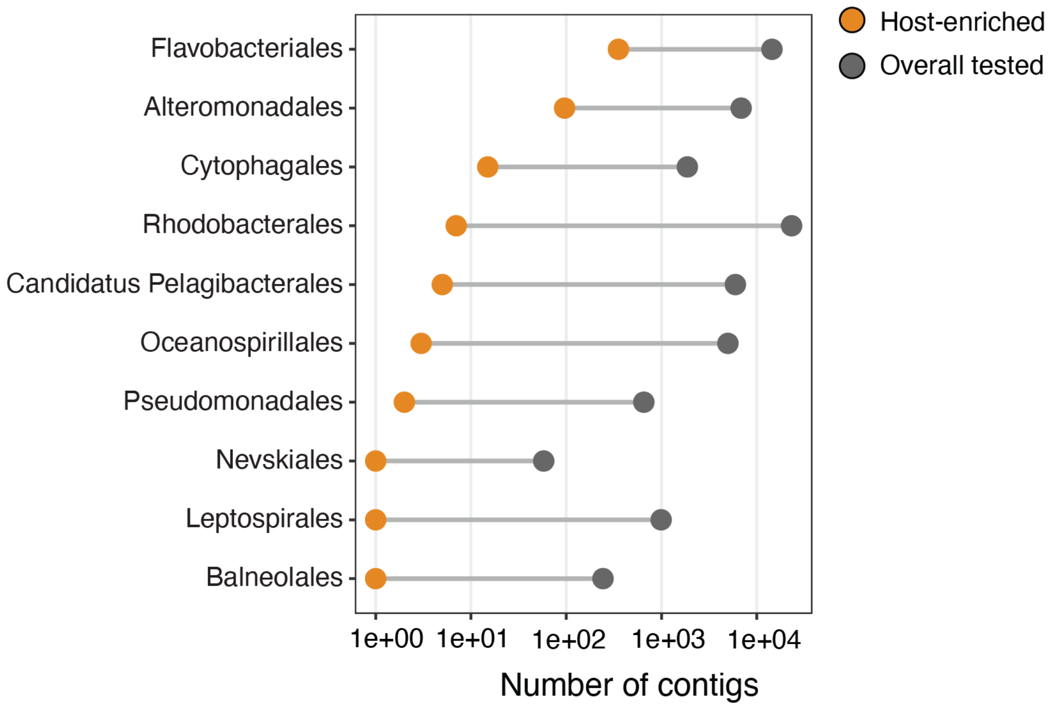


**Figure S5.** Dumbbell plot summarizing the number of contigs assigned to each major bacterial order compared to the subset of contigs significantly enriched in host-derived DOM (from differential analysis). Gray circles represent the total number of contigs assigned to each order, while orange circles indicate the number of contigs significantly upregulated following exposure to host DOM. The length of the connecting lines indicates the proportion of annotated contigs that were enriched, with shorter lines implying more were enriched for that bacterial group. Orders are ranked by the number of host-enriched contigs.

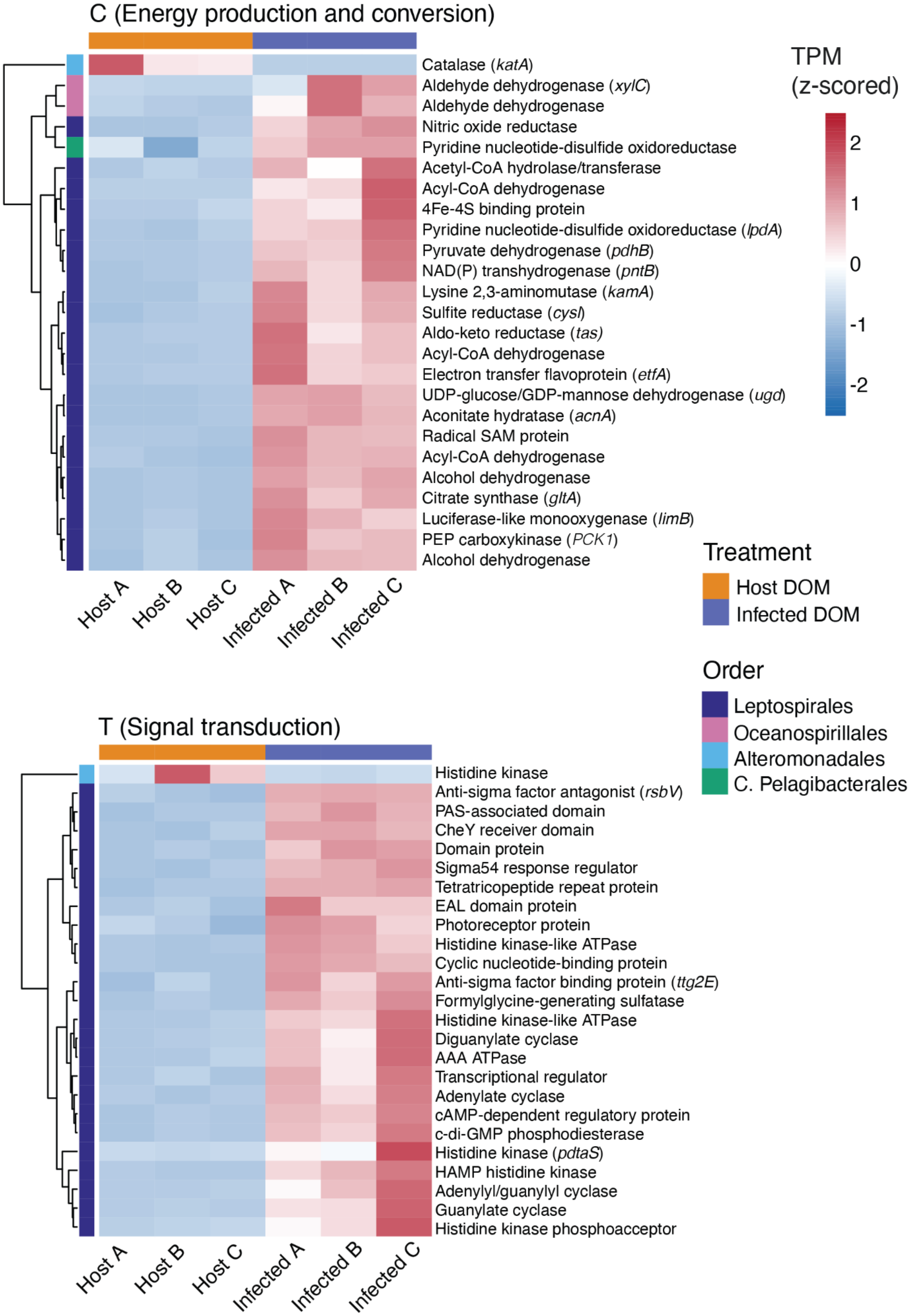

C (Energy production and conversion)
Catalase (*katA*)
Aldehyde dehydrogenase (*xylC*)
Aldehyde dehydrogenase
Nitric oxide reductase
Pyridine nucleotide-disulfide oxidoreductase
Acetyl-CoA hydrolase/transferase
Acyl-CoA dehydrogenase
4Fe-4S binding protein
Pyridine nucleotide-disulfide oxidoreductase (*lpdA*)
Pyruvate dehydrogenase (*pdhB*)
NAD(P) transhydrogenase (*pntB*)
Lysine 2,3-aminomutase (*kamA*)
Sulfite reductase (*cysI*)
Aldo-keto reductase (*tas*)
Acyl-CoA dehydrogenase
Electron transfer flavoprotein (*etfA*)
UDP-glucose/GDP-mannose dehydrogenase (*ugd*)
Aconitate hydratase (*acnA*)
Radical SAM protein
Acyl-CoA dehydrogenase
Alcohol dehydrogenase
Citrate synthase (*gltA*)
Luciferase-like monooxygenase (*limB*)
PEP carboxykinase (*PCK1*)
Alcohol dehydrogenase
Host A
Host B
Host C
Infected A
Infected B
Infected C
TPM (z-scored)
2
1
0
-1
-2
Treatment
Host DOM
Infected DOM
Order
Leptospirales
Oceanospirillales
Alteromonadales
C. Pelagibacterales
T (Signal transduction)
Histidine kinase
Anti-sigma factor antagonist (*rsbV*)
PAS-associated domain
CheY receiver domain
Domain protein
Sigma54 response regulator
Tetratricopeptide repeat protein
EAL domain protein
Photoreceptor protein
Histidine kinase-like ATPase
Cyclic nucleotide-binding protein
Anti-sigma factor binding protein (*ttg2E*)
Formylglycine-generating sulfatase
Histidine kinase-like ATPase
Diguanylate cyclase
AAA ATPase
Transcriptional regulator
Adenylate cyclase
cAMP-dependent regulatory protein
c-di-GMP phosphodiesterase
Histidine kinase (*pdtaS*)
HAMP histidine kinase
Adenylyl/guanylyl cyclase
Guanylate cyclase
Histidine kinase phosphoacceptor
Host A
Host B
Host C
Infected A
Infected B
Infected C

**Figure S6:** Differential expression of contigs within functional categories more strongly represented under infection-derived DOM. Heatmaps show the 25 contigs with the greatest changes in expression (adjusted $P$-values < 0.001) identified by DESeq2 within energy production and conversion (COG C; top) and signal transduction (COG T; bottom). These categories were chosen because they were among the COG classes more strongly associated with infection-enriched contigs (Fig. 5). Transcript abundance is shown as log-transformed TPM values standardized by row as Z-scores across biological replicates. Rows were clustered by their expression patterns, whereas sample columns were retained in treatment and replicate order. Order-level contig taxonomy was assigned in Kaiju. Functional labels were shortened from eggNOG-mapper annotation descriptions, and each row reflects a distinct contig, even in cases where they share the same label. Gene name is shown when assigned.

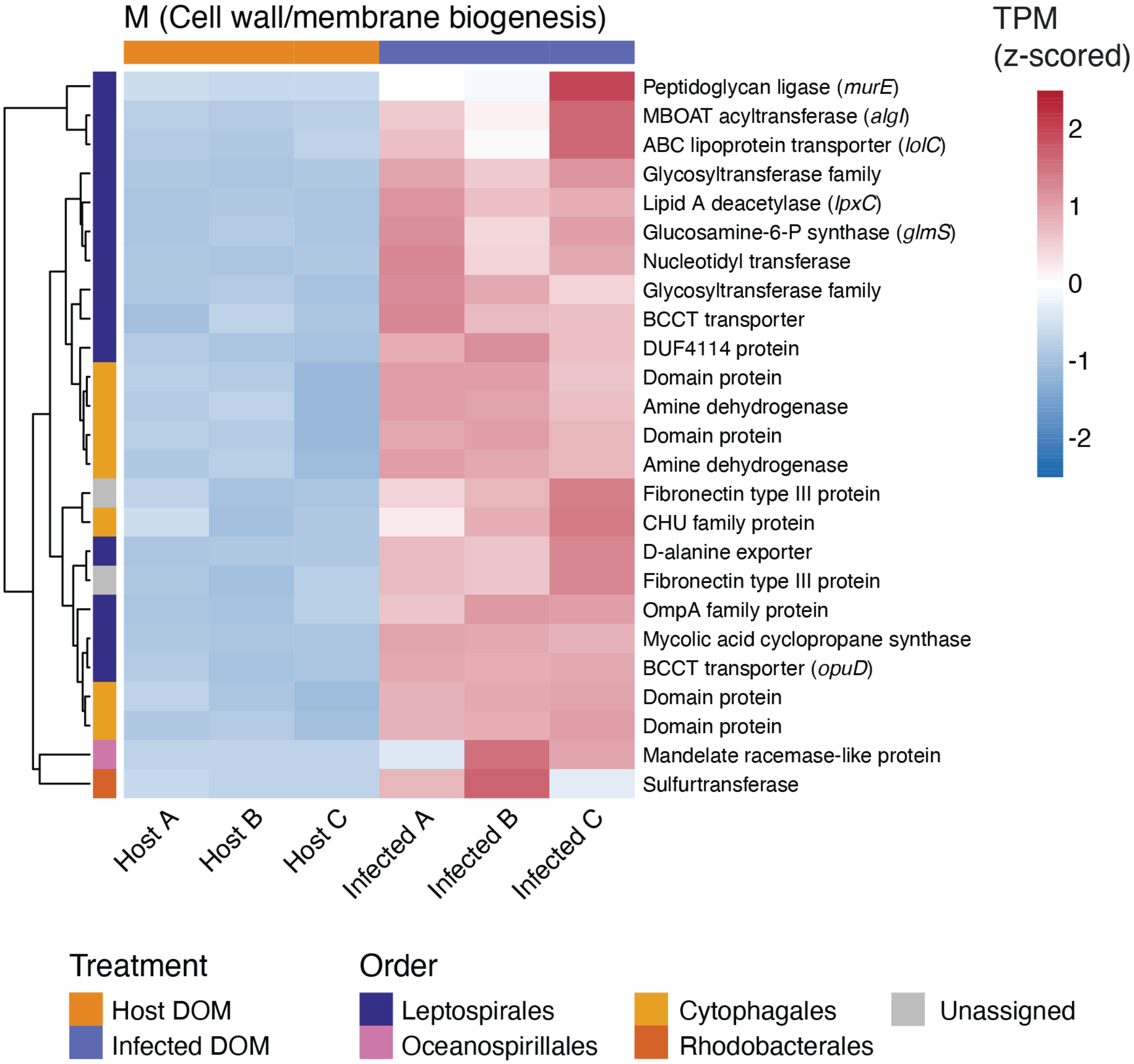



**Figure S7.** Differential expression of contigs associated with cell wall/membrane biogenesis (COG M) in bacterial communities exposed to host- or infection-derived DOM. The heatmap shows the 25 significantly and differentially expressed COG M contigs with the largest shrunken log2 fold changes (adjusted P-values $< 0.001$). Transcript abundance is shown as log-transformed TPM values standardized by row as Z-scores across biological replicates. Rows were clustered by their expression patterns, whereas sample columns were retained in treatment and replicate order. All 25 were more highly expressed in the infected treatment. Row annotation indicates bacterial order based on Kaiju taxa assignments, and the column annotation indicates DOM treatment. Functional labels were manually shortened from provided annotation descriptions for clarity, and some contigs had the same label but were distinct. Gene name is shown when assigned. Unassigned contigs lacked an order-level taxonomic assignment in Kaiju.

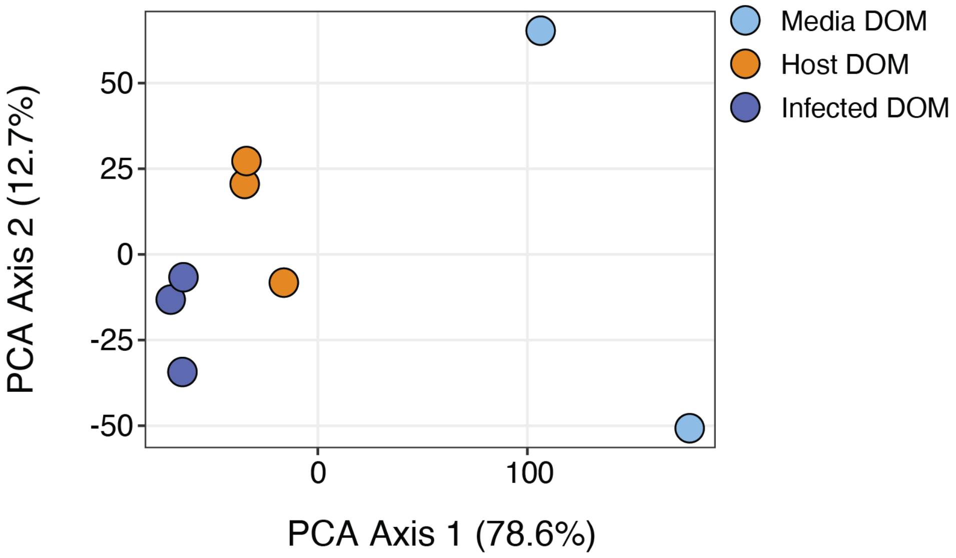


**Figure S8.** PCA of variance-stabilized bacterial transcript abundances from metatranscriptomes collected after 48 h of incubation with f/2 media, host-only, and infected DOM. See Fig. 3B for a similar PCA constructed without the media controls to better show separation between biological DOM treatments. All other details are the same as in Fig. 3.

**See Supplementary Files for Tables S1-S6**

**Table S1.** Untargeted LC-MS metabolite features detected by MZmine across infected, spore-only (4401), host-only, f/2 media, and pooled quality-control samples. For each feature, retention time (rt), mass-to-charge ratio (*m/z*), and LC-MS feature intensity are reported across samples. Intensities are based on peak areas. Blank cells indicate that a feature was not detected in that sample. Sample names ending in “_v2” represent additional LC-MS injections of the same biological sample (i.e., analytical re-runs). Pooled samples represent quality-control mixtures generated from aliquots of individual extracts. Additional LC-MS metadata and methods are available on the associated MetaboLights project page (MTBLS11219).

**Table S2.** Heterotrophic bacterial abundance (via flow cytometry) and DNA/RNA concentrations (via Qubit) associated with the bacterial-DOM incubation experiment. Samples include the initial natural bacterial community (T0), as well as media-, host-, and infection-derived DOM treatments over the incubation period at 6, 24, and 48 h. The volume of seawater filtered for DNA and RNA extraction is also reported. A DNA extraction blank and PCR no-template control (NTC) were included. Bacterial abundances are shown in scientific notation. “Too low” indicates DNA concentrations below the detection limit of the Qubit assay ($<0.005$ ng $\mu l^{-1}$).

**Table S3.** Summary statistics for the full metatranscriptomics workflow. Per sample values (infected, host, and f/2 DOM) show raw paired-end reads, reads remaining after quality trimming and rRNA removal, the percentage of raw reads retained after filtering, each samples contribution (in percentage) to the total MEGAHIT coassembly, and the percentage of reads mapping back to the shared reference metatranscriptome. Replicates are shown. Overall assembly statistics summarize the total read pairs used for coassembly, number and total length of assembled contigs, and contig length distribution. Coassembly N50 is the contig length at which 50% of the total assembled sequence length is contained in contigs of that length or longer. Taxonomic classification reports the number (and percent) of assembled contigs assigned by Kaiju. Protein statistics report the total open reading frames predicted in Prodigal and the number of predicted proteins >50 amino acids retained for downstream clustering and functional annotation.

**Table S4.** Dissolved organic carbon (DOC) concentrations (mg $l^{-1}$) measured during the *Amoebophrya-Scrippsiella* infection experiment. DOC concentrations are reported for each biological replicate and sampling day in host-only, spore-only, and infected treatments. DOC and exometabolite samples were not collected from infected samples at T0 because treatment-specific differences were not expected immediately following experimental setup, when conditions were comparable to the controls.

**Table S5.** Differentially abundant metabolite features with putative SIRIUS/CANOPUS compound-class annotations. Features were grouped as infection-enriched, infection-depleted, or host-enriched based on significant differential abundance across infected, host-only, and spore-only cultures, with log2 fold changes and adjusted *P*-values

(Benjamini-Hochberg) reported for the relevant pairwise contrasts. SIRIUS ion mass ($m/z$), retention time, molecular formula, adduct, ClassyFire superclass, class, and subclass assignments are shown for features with CANOPUS subclass probability scores ≥0.5. The most specific ClassyFire assignment and associated probability are also reported, which were often subclass. Feature IDs correspond to the MZmine features in Table S1. Compound classifications are putative and do not represent confirmed metabolite identifications.

**Table S6.** Significant differentially expressed bacterial contigs with single COG functional assignments used for community-level functional comparisons. Differential expression was assessed with DESeq2 using raw contig counts from the complete bacterial metatranscriptome comparing communities exposed to host- and infection-derived DOM. Contigs with adjusted $P$-values < 0.001 (Benjamini-Hochberg) were considered significant, and shrunken log2 fold-change estimates are reported. Positive log2 fold changes indicate greater expression under infection-derived DOM, with negative values indicating greater expression under host-derived DOM; the corresponding direction is also reported explicitly. Taxonomic assignments are shown at the bacterial order level where available. Functional annotations were generated with eggNOG-mapper and include the COG category letter, broad functional class, category description, and gene name (when available). Poorly characterized COG categories R (general function prediction only) and S (function unknown) were included here but removed prior to visualization (Fig. 5; Figs. S6-7).
